# Rheo-NMR tracking with Thioflavin-S reveals shear-dependent divergence in tau fibril formation

**DOI:** 10.64898/2026.12.03.771261

**Authors:** Soki Shimizu, Erik Walinda, Taiki Kobayashi, Kyohei Arita, Daichi Morimoto

## Abstract

Tau fibrils, hallmarks of Alzheimer’s and other neurodegenerative diseases, adopt disease-specific structures that agitation can alter even under identical solution conditions. However, how hydrodynamic stress influences assembly remains unclear. Here, we used rheological nuclear magnetic resonance spectroscopy to simultaneously monitor thioflavin-S (ThS) and tau dGAE fragments during fibril formation. ThS showed different fluorescence spectra for the two fibril preparations. Its ¹H resonance shifted progressively downfield under low shear but rapidly upfield with partial recovery under high shear. The initial ThS response was 31-fold faster under high shear and preceded substantial loss of NMR-observable tau. These trajectories reveal shear-dependent changes in dye environments and suggest that different intermediate states are populated under low and high shear during tau fibril formation.

## Introduction

Tau is a microtubule-associated protein responsible for stabilizing the neuronal cytoskeleton. In tauopathies–a diverse group of neurodegenerative diseases including Alzheimer’s disease (AD), Pick’s disease (PiD), and progressive supranuclear palsy (PSP)–tau forms characteristic fibrillar protein aggregates in patient brains, such as neurofibrillary tangles in AD, Pick bodies in PiD, and globose neurofibrillary tangles in PSP [1–3]. Recent cryogenic electron microscopy (cryo-EM) studies have revealed that these tau aggregates exhibit structural polymorphism, adopting distinct molecular folds characteristic of each disease [3]. Structural polymorphism can be reproduced *in vitro* using recombinant protein constructs, where fibrillar morphology depends on physical and chemical parameters, including pH, salts, construct length, and hydrodynamic stress (agitation or shear) [4–7]. In particular, the tau fragment dGAE (residues 297-391) forms two distinct fibril structures under different agitation regimes even within identical solution environments [4]. Hydrodynamic stress exerts rotational and extensional effects on molecules in solution, which can influence multiple molecular steps in fibril formation, including nucleation, elongation, fragmentation, and maturation [7–9]. Indeed, similar to tau, other amyloidogenic proteins such as amyloid-β and β-lactoglobulin are also reported to form distinct fibril morphologies under different mechanical stress conditions [9–11]. Although it is known that chemical factors such as polyanions and metal ions modulate tau fibril assembly [6, 12], it remains unclear how physical agitation drives structural selection–and precisely when structural divergence occurs during assembly.

Unraveling how structural divergence occurs requires time-resolved spectroscopic methods capable of tracking conformational transitions in real time. To date, Thioflavin-T (ThT) fluorescence spectroscopy remains the standard tool for monitoring fibril formation kinetics [13, 14], since ThT binds to cross-β structures in amyloid fibrils formed by diverse proteins with different amino acid sequences [15]. Consequently, ThT fluorescence effectively quantifies the mass of the growing aggregate upon fibril formation, facilitating kinetic analyses [16] and screening of drugs or chaperones that inhibit fibril formation [17]; however, ThT fluorescence has limited ability to discriminate between distinct fibril polymorphs [18]. In contrast, alternative amyloid-binding dyes–such as Thioflavin-S (ThS) and (E,E)-1-Fluoro-2,5-bis(3-hydroxycarbonyl-4-hydroxy)-styrylbenzene (FSB)–as well as natural polyphenols like curcumin and anthocyanin, exhibit morphology-dependent fluorescence spectral signatures upon binding [19]. Although such dye-based fluorescence spectroscopy techniques have the potential to monitor specific fibril morphology formation, fluorescence emission peaks in solution are inherently broad and thus of low specificity. Because changes in fluorescence intensity are simultaneously governed by dye binding affinity, binding orientation, quantum yield, and quenching, broad and overlapping emission signals make it difficult to track polymorph-specific structural transitions in real time.

Nuclear magnetic resonance (NMR) spectroscopy offers an alternative to fluorescence measurements, since differences in fibril structure can alter dye–protein contacts and hence dye chemical shifts. Rheological NMR (Rheo-NMR) allows these changes to be monitored in real time during fibril formation under shear flow within the sample tube [20]. Indeed, we previously traced ^1^H NMR signals of ThT in real-time during fibril formation of superoxide dismutase 1 (SOD1) and monitored the decrease in the monomeric state of ThT and the increase in the oligomer/fibril-binding states of ThT [21]. Therefore, extending this approach to dyes with morphology-dependent responses could allow us to follow the formation of different fibril types in real time through changes in dye chemical shifts.

In this study, we focused on tracking tau dGAE fibril formation in real time under controlled shear using ThS-observed ^1^H Rheo-NMR spectroscopy. Because tau dGAE exhibited polymorphism depending on the magnitude of mechanical stress [4], we applied different shear stress to tau dGAE in Rheo-NMR in the presence of ThS and monitored specific ^1^H resonances of ThS as distinct fibril morphologies developed. By evaluating the time-resolved chemical shift trajectories of the bound dye, this approach provides a spectroscopic tool to investigate when mechanical stress drives structural divergence during tau fibril formation.

## Results

### Tau fibrils prepared under different mechanical stress showed distinct morphologies and dye-binding profiles

To test whether mechanical stress generates tau dGAE fibrils with distinct morphologies, we applied gentle (300 rpm) or vigorous (1500 rpm) orbital shaking to tau monomer solutions. Previous cryo-EM studies have shown that varying agitation speed can generate distinct protofilament folds, although such differences cannot be reliably resolved by negative-stain transmission electron microscopy (TEM) alone [4]. Indeed, TEM showed morphological differences between the two preparations: 300 rpm agitation generated elongated fibrillar assemblies, whereas 1500 rpm produced shorter and more bundled aggregates (Figure 1a). To further examine the underlying protofilament structures at higher resolution, we analyzed fibrils formed under both agitation conditions by cryo-EM (Figure 1b; Figure S1 and Supplementary Table S1). Three-dimensional reconstruction identified quadruple helical filaments (QHFs), consisting of four protofilaments (Figure 1b left; S1 left), at 300 rpm, whereas triple helical filaments (THFs), consisting of three protofilaments (Figure 1b middle; S1 middle), and paired helical filament (PHF)-like structures, consisting of two protofilaments (Figure 1b right; S1 right), were observed at 1500 rpm. While QHFs accounted for 100% of the filament segments selected for three-dimensional reconstruction from the 300 rpm sample, THFs and PHF-like structures accounted for 91.1% and 8.9%, respectively, in the 1500 rpm sample (Figure S1). Notably, both the QHF and THF maps showed protofilaments with C-shaped cross sections similar to those reported by Lövestam and colleagues for tau (297–391) [4], although the resolution of our maps precluded a residue-level comparison. In their study, however, they observed a mixture of PHFs, THFs, and QHFs at 200 rpm and a single filament type with more elongated protofilament cores in cross-section at 700 rpm [4]. Although differences in agitation equipment may partly explain the variation in filament populations and cross-sectional shapes between studies, the distinct protofilament arrangements of the QHFs and THFs observed in our two preparations may produce different fibril surface structures that could influence dye–fibril interactions.

**Figure 1.**
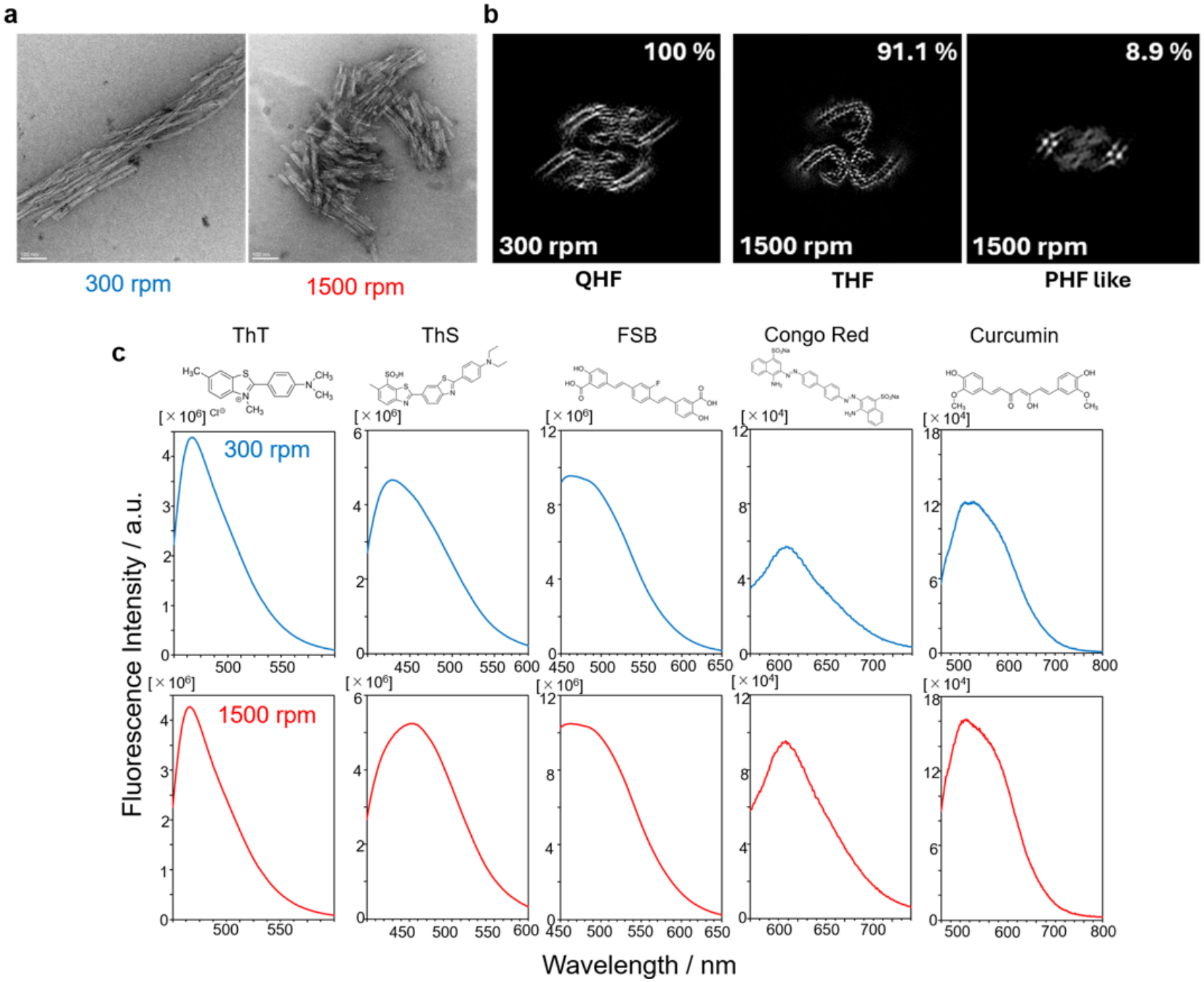
Morphological and dye-binding characterization of tau fibrils prepared under different agitation stress. **a**, Representative TEM images of tau fibrils agitated at different frequencies. Scale bars, 100 nm. **b,** Cross-sectional slices through the final refined three-dimensional cryo-EM reconstructions of tau fibrils prepared by orbital shaking at 300 rpm (left) and 1500 rpm (middle and right), viewed perpendicular to the filament axis. The quadruple helical filament (QHF), triple helical filament (THF), and paired helical filament (PHF)-like reconstructions reached resolutions of 4.64, 3.42, and 7.31 Å, respectively. Percentages indicate the proportions of each filament type among the filament segments selected for three-dimensional reconstruction under each preparation condition. The relative population of each filament type was calculated by dividing the number of particles used in its final refinement by the total number of particles used in the final refinements of both filament types. **c**, Fluorescence spectra of amyloid-binding dyes including ThT, FSB, ThS, Congo red, and curcumin in the presence of distinct types of tau fibrils. Upper and lower panels indicate profiles of tau fibrils prepared at 300 rpm (blue) and 1500 rpm (red), respectively. Chemical structures of individual dyes are displayed above the top panels; for ThS, the structure of the major component is shown.

Next, to examine whether these morphological differences affect the binding properties of amyloid-binding dyes and polyphenols, we measured fluorescence spectra for five standard probes—ThT, FSB, ThS, Congo red, and curcumin—in the presence of these two types of fibrils (Figure 1c). Spectral responses were evaluated by comparing maximum fluorescence intensity and barycentric mean wavelength (λ_bm_), describing signal magnitude and emission-weighted mean wavelength, respectively (Figure S2). For ThT, FSB, Congo red, and curcumin, the differences in λ_bm_ between fibrils prepared at 300 rpm and those at 1500 rpm were minimal, ranging from 0.8 to 2.7 nm (Figure 1c and S2). However, the maximum fluorescence intensities of Congo red and curcumin were substantially larger for fibrils prepared at 1500 rpm than those prepared at 300 rpm (66.0 % and 32.2 % higher, respectively). In contrast, ThS displayed a striking 5.9 nm red-shift in λ_bm_, measuring 472.3 nm for fibrils prepared at 300 rpm versus 478.2 nm for those prepared at 1500 rpm, accompanied by a slightly larger maximum intensity (12.3 % higher). Thus, while probes such as Congo red and curcumin reflect morphological variations through differences in emission intensity, ThS uniquely exhibits distinct responses in both emission wavelength and intensity. These observations demonstrate that ThS is sensitive to the distinct binding microenvironments of the two fibril architectures [22], suggesting that its responses to tau polymorphism can be utilized to track structural evolution via real-time ^1^H NMR chemical shift changes.

### ThS exhibits shear-dependent NMR resonance changes upon tau fibril formation

To track structural transitions during tau fibril formation via ThS responses, we performed Rheo-NMR measurements under low (136 s^-1^) and high (680 s^-1^) shear conditions–representing a five-fold difference in mechanical stress, analogous to the agitation experiments (Figure 1). Prior to Rheo-NMR experiments, we characterized the ^1^H NMR spectrum of ThS in DMSO-*d*_6_. The obtained spectrum was consistent with the heterogeneous composition of commercial ThS [23](Figure S3). Rather than attempting a full structural assignment of all individual components, we focused on the well-resolved and highly reproducible ThS-derived resonances at 7.88 ppm (the most intense peak is designated as peak 1) to serve as a reporter signal for kinetic analyses (Figure 2a top gray dashed line). Based on a previous study, this resonance can be assigned to the two equivalent protons on each terminal aniline ring adjacent to the benzothiazole group of the two known major constituents of ThS (Figure S4) [23]. In addition, Rheo-NMR samples were prepared in D_2_O buffer to minimize spectral overlap with protein signals, as the backbone amide protons of intrinsically disordered tau rapidly exchange with solvent deuterons, effectively eliminating backbone amide resonances from the spectrum. Using this setup, we tracked both the chemical shift and signal intensity of peak 1 throughout tau fibril formation under low shear (136 s⁻¹), high shear (680 s⁻¹), and quiescent (non-sheared) conditions as a control. After the measurements, visible aggregates were present in both sheared samples.

**Figure 2.**
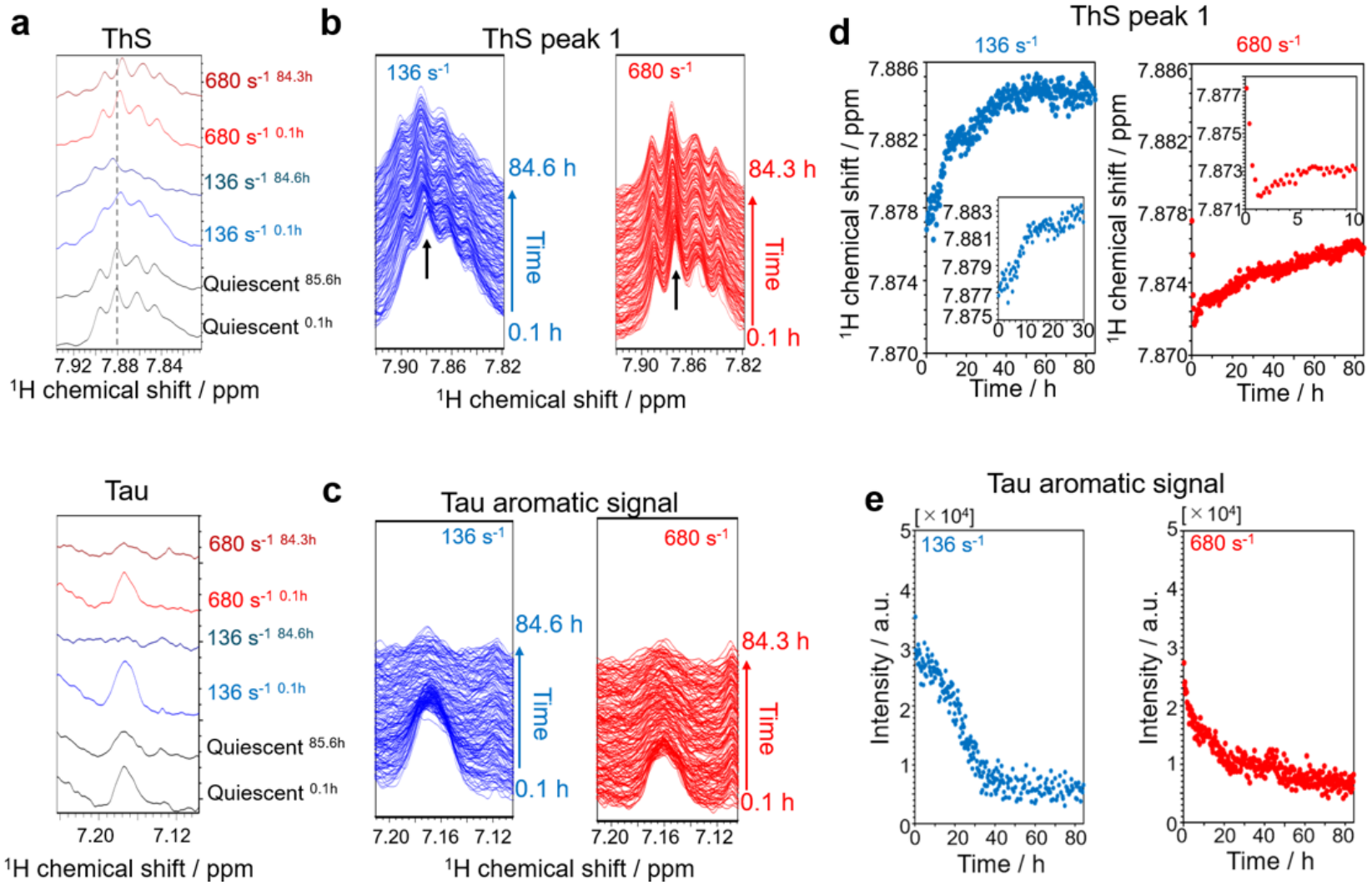
ThS ^1^H NMR analysis of tau fibril formation under low and high shear conditions. Data under low shear (136 s⁻¹), high shear (680 s⁻¹), and quiescent conditions are shown in blue, red, and black, respectively. **a**, Comparison of ^1^H NMR spectra of ThS peak 1 (top) and the tau aromatic signal (bottom) under quiescent and sheared conditions. Initial and final spectra are shown, with measurement times indicated in superscript. The vertical gray dashed line at 7.88 ppm marks the chemical shift of ThS peak 1 under quiescent conditions as a visual guide. **b–c**, Time-resolved ¹H NMR spectra of ThS peak 1 (**b**) and the tau aromatic signal (**c**) during fibril formation under low shear (left) and high shear (right). Arrows in **b** indicate ThS peak 1. **d–e**, Time courses of the chemical shift of ThS peak 1 (**d**) and the intensity of the tau aromatic signal at 7.16 ppm (**e**) under low shear (left) and high shear (right). Insets in **d** show enlarged views of the early time regions of the chemical-shift trajectories.

To assess the spectral changes under the two shear conditions examined here (low and high), we first compared the initial and final spectra from each continuous measurement series (Figure 2a, top). At the start of both experiments, peak 1 appeared at 7.877 ppm. By the final time points, this peak shifted to 7.884 ppm under low shear (a downfield shift of +0.007 ppm) and to 7.876 ppm under high shear (an upfield shift of -0.001 ppm), yielding small, but measurable chemical shift changes with a net difference of 0.008 ppm between the two conditions. To investigate how these contrasting endpoints arose, we subsequently analyzed the time-series of consecutively acquired spectra (Figure 2b and S5a).

Analysis of the time-resolved ^1^H NMR spectra revealed distinct kinetic profiles across quiescent, low-shear, and high-shear conditions (Figure 2d and S5b). Under quiescent conditions, i.e., in the absence of shear stress and thus no fibrils formed, peak 1 exhibited minimal changes during the measurement period (Figure S5b), and overall, the time-dependent spectral drift was negligible in the absence of shear stress. However, under low shear, the chemical shift of peak 1 increased throughout the measurement at a nonuniform rate, displaying an initial downfield shift, a short plateau around 15 h, and a secondary downfield shift during the later phase (Figure 2d left). By contrast, under high shear, peak 1 followed a non-monotonic trajectory: it initially shifted upfield to 7.871 ppm (a maximum change of -0.006 ppm) before shifting back toward its initial position (Figure 2d right). Not only peak 1, but also other ThS-derived resonances showed similar shear-dependent trajectories (Figure S6). Under low shear, these ThS resonances showed net downfield shifts of +0.006 to +0.008 ppm, whereas under high shear, they exhibited transient upfield shift of −0.005 to −0.006 ppm followed by recovery toward final values of approximately −0.001 ppm (Figure 2d right and S6 bottom). Thus, these contrasting trajectories suggest that low and high shear induce fundamentally distinct structural evolutionary pathways during tau assembly. Importantly, under both shear conditions, these non-monotonic trajectories indicate that ThS binding does not follow a simple two-state (free to fibril-bound) mechanism, but rather involves multiple state along each reaction pathways. Thus, these trajectories suggest transient changes in the environments sampled by ThS during tau fibril formation.

Notably, the intensity of peak 1 decreased to 70.5 ± 3.6 % and 68.0 ± 4.1 % (uncertainties from propagated spectral noise) of its initial value at the final point of experiments under low and high shear, respectively (Figure S7). Crucially, the continuous decrease in signal intensity alongside the chemical shift recovery observed under high shear rules out simple post-fibril formation dye dissociation into the unbound state (Figure S6 b,c right; S7). Instead, it demonstrates that ThS remains associated with the fibrils while the binding microenvironment changes, reflecting interactions of ThS with distinct phase-dependent tau aggregate species. In addition, the observed intensity changes indicate a relatively weak interaction between ThS and tau aggregates under both conditions, where concurrent chemical shift changes and signal attenuation reflect binding in the fast exchange regime on the NMR timescale. Although we previously observed severe signal attenuation alongside chemical shift changes for ^1^H NMR resonances of ThT during interaction with SOD1 amyloid fibrils [21], these spectral differences are likely attributed to distinct protein-to-dye ratios in the experiments (i.e., 1:10 in this study vs. 8:1 previously). Nevertheless, both systems exhibit similar weak intermolecular interactions between protein fibrils and dye molecules. ThS has been reported to exhibit different affinities for paired helical and straight tau filaments isolated from Alzheimer’s disease brain [22], supporting the possibility that the distinct chemical-shift trajectories observed here reflect differences in ThS–aggregate interactions. Together, these observations demonstrate that shear-dependent chemical shift and intensity profiles reflect distinct binding microenvironments associated with shear-induced tau polymorphism.

### Time-resolved Rheo-NMR reveals shear-dependent tau aggregation kinetics

To quantitatively analyze the time-dependent ThS chemical shift (*δ*) trajectories *δ*(*t*), we first evaluated conventional kinetic representations. Standard fluorescence-based aggregation assays typically track aggregate mass growth, which generally follows simple sigmoidal kinetic curves [14]. In contrast, NMR chemical shifts report directly on the evolving local binding microenvironment of the dye via changes in the local electronic (chemical) shielding experienced by the ThS nuclei, giving rise to non-canonical trajectory profiles. Consequently, standard kinetic models—such as a single exponential decay or a single sigmoidal function—failed to reproduce the observed trajectories, and failed to capture the non-monotonic upfield shift and subsequent downfield recovery under high shear (Figure S8 and Table S2). Visual inspection of the data indicated two distinct regimes: a rapid initial response upon shear application followed by a slower cooperative transition (Figure 2d right). To describe both phases within a unified expression, we choose a parameterization *δ*(*t*) that combines an initial exponential term with a late-stage sigmoidal transition, bridged by a smooth switching function:

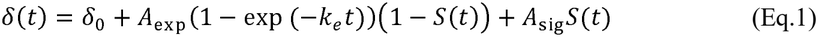

Here, *S*(*t*) is a smooth sigmoidal switching function defined as:

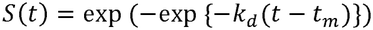

The parameter *δ*□ denotes the baseline chemical shift of ThS, while *A*_exp_ and *A*_sig_ describe the amplitudes of the early and late contributions, respectively. The apparent rate constant *k*_e_ characterizes the early response, whereas *t*_m_ and *k*_d_ specify the inflection time and steepness of *S*(*t*), respectively.

Under low shear, the chemical shift trajectory reflects a continuous downfield progression driven by positive amplitudes (*A*_exp_, *A*_sig_ > 0). This process begins relatively slowly, characterized by an initial rate constant *k*_e_ = 0.105 ± 0.024 h^-1^ before transitioning into the sigmoidal phase at an inflection time of *t*_m_ = 30.8 ± 2.5 h. In contrast, high shear induced a drastically accelerated initial response (*k*_e_ = 3.27 ± 0.42 h^-1^ – a 31-fold kinetic enhancement over the low shear condition). Although both fitted amplitudes are negative, the magnitude of the early contribution is more than double that of the late phase (*i.e*., | *A*_exp_ | > 2 | *A*_sig_ |). This difference in magnitude describes the rapid initial upfield shift as well as the subsequent longer downfield recovery (Figure 2d right). In addition, a smaller *k_d_* value indicates a broader sigmoidal transition. Under high shear, *t_m_* reached its lower fitting bound and could not be reliably estimated. Thus, the dual-phase model summarizes each chemical-shift trajectory using a common set of fitted parameters, enabling comparison of ThS responses between the two shear conditions.

Next, to examine how ThS chemical shift changes are temporally related to tau aggregation, we tracked the intensity of protein-derived ^1^H NMR signals in the same time-resolved spectra (Figure 2a bottom; c and e). Although D_2_O buffer was used to suppress exchangeable protein amide signals, non-exchangeable aromatic proton resonances at 7.16 ppm remained clearly detectable (Figure S9). Under low shear, the protein-derived aromatic proton signal at 7.16 ppm exhibited sigmoidal attenuation, yielding a fitted inflection time (*t*_m_) of 24.2 ± 1.1 h (Figure 2e left; S10 b left; Table S3). By contrast, under high shear, the protein signal decayed exponentially with a decay time constant (τ = 1 / *k*) of 18.4 ± 1.7 h (Figure 2e right; S10 b right; Table S3). Protein signal attenuation during aggregation is consistent with the incorporation of NMR-observable tau species into NMR-invisible aggregates. The tau aromatic signal showed less attenuation under quiescent conditions than under either shear condition (Figure S10a). The distinct attenuation profiles under low and high shear support faster tau aggregation at the higher shear rate.

Low shear exhibited a short lag phase, whereas no such lag phase was apparent under high shear (Figure 2e). Because a lag phase is characteristic of nucleation-dependent fibril formation, the absence of a detectable lag phase under high shear suggests that stronger shear accelerates early nucleation-dependent events. Intriguingly, the ThS chemical shift, ThS signal intensity, and protein signal intensities exhibited distinct time courses (Figure 2d, 2e, and S7). These differences likely reflect the different sensitivities of these observables to chemical exchange, transverse relaxation, and changes in the populations of NMR-observable species. These distinct time courses show that ThS chemical shifts and tau signal intensities provide complementary information on changes in dye environments and tau aggregation.

Overall, real-time Rheo-NMR enables simultaneous tracking of changes in the NMR properties of ThS and tau during fibril formation, revealing distinct, shear-dependent tau assembly processes. Together, these results reveal that fluid shear modulates tau aggregation through distinct transient intermediate states, potentially contributing to fibril polymorphism.

## Discussion

Simultaneous monitoring of ThS and tau by Rheo-NMR revealed shear-dependent changes in dye environments and their temporal relationship to tau aggregation. Notably, the opposite directions of the initial ThS chemical-shift changes reflect differences in the local environments sampled by the dye during fibril assembly under low and high shear (Figure 2d). As shown previously, tau fibrils with distinct folds differ in side-chain orientation and solvent exposure [4]. These differences could alter the electrostatic environment and local interactions experienced by ThS, producing different shielding effects at the observed aromatic protons of ThS and potentially accounting for the opposite chemical-shift changes. Indeed, fibrils prepared under different agitation conditions exhibited distinct filament architectures (Figure 1b). Moreover, the separation between the ThS chemical shifts under low and high shear narrowed at later stages of assembly (Figure 2d). This narrowing suggests that differences in the ThS-sampled environments may be more pronounced during intermediate stages of assembly than in the resulting fibrils. The early chemical-shift divergence could therefore reflect transient interactions of ThS with structurally distinct fibril intermediates formed under different shear conditions. This interpretation is consistent with previous time-resolved cryo-EM studies showing polymorphic tau intermediates that disappear as mature filaments emerge [24].

The ThS chemical-shift and protein-intensity trajectories during the same early period also provide complementary perspectives on the role of intermediates in tau assembly (Figure 2d and 2e left). Under low shear, the transient plateau in the ThS chemical shift around 15 h may reflect interactions with intermediate assemblies that maintain a relatively stable local environment for the dye. Intriguingly, during this period, the protein signal decreases gradually before its subsequent rapid attenuation, suggesting that these interactions occur near the transition from an apparent lag phase to the growth phase of fibril formation. These observations are consistent with previous reports of large tau oligomers accumulating before extensive fibril formation and protofibrils appearing transiently during early aggregation [25, 26]. Indeed, after approximately 20 h, the more pronounced chemical-shift changes and protein-signal attenuation may reflect the transition to a rapid growth phase of tau aggregation (Figure 2d and 2e, left). By contrast, under high shear, such oligomeric or protofibrillar intermediates may be shorter-lived, potentially explaining the absence of a comparable chemical-shift plateau and an apparent lag phase in protein-signal attenuation. Together, the dye and protein time courses suggest that shear alters the persistence of intermediate assemblies during tau fibril formation. These observations highlight the ability of Rheo-NMR to probe transient intermediate states through their effects on dye environments and protein signals.

While the ThS chemical-shift and protein-intensity changes provide complementary insights into early tau assembly, their later transitions differed in timing (Figure 2d and 2e). As noted above, protein-signal attenuation can arise from changes in NMR-visible tau populations, molecular motions, and chemical-exchange broadening associated with interconversion between states. In contrast, the ThS chemical shift reflects the local environments sampled by the observable dye. As the populations of oligomers, protofibrils, and mature fibrils evolve, changes in binding-site availability and affinity could redistribute ThS among these environments on a time scale different from that of protein-signal attenuation. Structural rearrangements within existing assemblies could likewise modify dye interactions without a proportional change in protein-signal intensity. These processes could account for the temporal differences between the two observables, highlighting the value of simultaneously monitoring dye–assembly interactions and protein NMR visibility.

Compared with conventional dye-fluorescence assays, Rheo-NMR tracks dye resonances spectroscopically alongside protein NMR visibility. ThS provides an indirect probe of assemblies along the fibril formation pathway whose own resonances are broadened beyond detection [27], extending monitoring to stages inaccessible through direct protein observation alone. However, the heterogeneous composition and unresolved binding modes of ThS limit direct structural interpretation. Future cryo-EM analysis of samples recovered from the Rheo-NMR experiments could link these trajectories to specific fibril polymorphs, and residue-resolved NMR could clarify the accompanying changes in tau protein itself.

## Acknowledgements

This study was supported by JSPS KAKENHI (grant numbers JP22K06168, JP22K06161, JP25H02265, JP25H01301, JP26K23177, and JP26K23170), by JST FOREST Program (grant number JPMJFR2227), JST SPRING Program (Grant Number JPMJSP2110), ISHIZUE 2026 of Kyoto University, and by Advanced Research Infrastructure for Materials and Nanotechnology in Japan (ARIM) of the Ministry of Education, Culture, Sports, Science and Technology (MEXT) (project issue number 25KT0014). The cryo-EM experiments were performed at the cryo-EM facility of the RIKEN Centre for Biosystems Dynamics in Yokohama, Japan.

## Author contributions

S.S. performed experiments, analyzed and interpreted the data, and wrote and revised the manuscript. T.K. and K.A. performed cryo-EM analysis. E.W. and D.M. supervised the research, contributed to discussions, and reviewed and edited the manuscript. All authors reviewed and revised the manuscript.

## Data Availability Statement

The data supporting the findings of this study are included in the article and its supplementary materials. Additional underlying data are available from the corresponding author upon reasonable request.

## Materials and Methods

### Expression and Purification of tau dGAE

Recombinant human tau dGAE, corresponding to residues 297−391, was expressed in *Escherichia coli* BL21(DE3) cells using LB media and purified essentially as described previously [4]. Briefly, bacterial cells were harvested by centrifugation and resuspended at 10 mL g^−1^ of cell pellet in lysis buffer containing 50 mM MES, pH 6.0, 10 mM EDTA, and cOmplete EDTA-free protease inhibitor cocktail (Merck). Cell lysis was performed by sonication on ice using 2 seconds on and 5 seconds off pulses with a total sonication-on time of 10 minutes. Following centrifugation at 20,000 ×g for 20 minutes at 4 °C, the supernatant was loaded onto a 5 mL HiTrap SP HP column (Cytiva) equilibrated with the buffer A containing 50 mM MES, pH 6.0, and 10 mM EDTA. After sample application, the column was washed with 10 column volumes of the buffer A, and the bound proteins were eluted with a 20-column-volume linear gradient from 0 to 100% of the buffer B, consisting of 50 mM MES, pH 6.0, 10 mM EDTA, and 1 M NaCl. The purity of fractions was analyzed by SDS-PAGE. The fractions containing tau dGAE were precipitated by adding ammonium sulfate at 0.3 g mL^−1^ of the sample solution. After incubation for 30 minutes at 4 °C, the precipitated proteins were collected by centrifugation at 20,000 ×g for 20 minutes at 4 °C. The pellet was resuspended in 5 mL of the buffer A and further purified by size-exclusion chromatography using a Superdex 75 pg 16/600 column (Cytiva) equilibrated with the buffer A. The purity of fractions was analyzed by SDS-PAGE and the fractions containing tau were buffer-exchanged into the phosphate buffer, pH 7.4, containing 10 mM sodium phosphate and 10 mM dithiothreitol (DTT). The purified protein was concentrated to 4 mg mL^−1^ and used for subsequent experiments.

### Fibril formation by Agitation

Tau fibrils were prepared based on a previously reported method [19]. Briefly, for the 300 rpm condition, protein solution of 4 mg mL^−1^ was incubated at 37 °C for 3 days using a BioShaker BR-23FH·MR (TAITEC). For the 1500 rpm condition, the mixture was incubated at room temperature for 3 days using a Cute Mixer CM-1000 (EYELA). To prepare seeds for the subsequent round, the obtained tau fibrils were sonicated on ice, and the resulting fibril fragments were mixed with freshly prepared tau monomer at a seed-to-monomer ratio of 1:9. This serial seeding procedure was repeated for six rounds under the respective agitation conditions to obtain morphologically homogeneous fibril preparations.

### Transmission electron microscopy

Transmission electron microscopy (TEM) images were obtained by using a JEM-2200FS instrument (JEOL). The sample was loaded onto a collodion-coated grid and negatively stained with EM Stainer (Nisshin EM).

### Cryo-EM Grid Preparation, Data collection and data processing

Quantifoil Au R1.2/1.3 grids (300 mesh; Cat. No. M2955C-1) were glow-discharged for 2 minutes using the HARD mode of a PIB-10 ion bombardment system (Vacuum Device, Inc.). A 3 µL aliquot of each tau sample was applied to a grid and vitrified in liquid ethane cooled by liquid nitrogen using a Vitrobot Mark IV (Thermo Fisher Scientific).

Cryo-EM data were collected using a 300-kV Titan Krios G4 transmission electron microscope (Thermo Fisher Scientific) at RIKEN (Yokohama, Japan), equipped with a K3 Summit direct electron detector (Gatan) and a BioQuantum energy filter with a slit width of 15 eV. A total of 6,712 and 6,003 movies were collected for tau filaments prepared by agitation at 300 and 1500 rpm, respectively. Data were acquired automatically using EPU software at a nominal magnification of ×105,000, corresponding to a calibrated pixel size of 0.83 Å/pixel, with an exposure time of 2.6 seconds and a total electron dose of 55.8 e⁻/Å².

Initial image processing was performed using RELION v5.1.0 [28]. Beam-induced motion was corrected, and defocus and other contrast transfer function (CTF) parameters were estimated. For tau filaments prepared by agitation at 300 rpm, 1,081,123 particles were manually picked from 6,712 micrographs. Subsequent reference-free 2D classification and particle selection yielded 37,856 filament segments for further processing. An initial 3D model was generated using relion_helix_inimodel2d with a cross-over distance of 122 nm. Following initial 3D auto-refinement, Bayesian polishing and CTF refinement were conducted, followed by additional rounds of 3D auto-refinement. The final cryo-EM map was obtained at a resolution of 4.64 Å after post-processing, based on the Fourier shell correlation (FSC) = 0.143 criterion.

For tau filaments prepared by agitation at 1500 rpm, 6,003 movies were subjected to motion correction and CTF estimation, followed by automated picking of 3,460,129 filament segments. Subsequently, reference-free 2D classification and particle selection were performed to separate morphologically distinct triple-helical filaments (THFs) and paired helical filament (PHF)-like structures. A total of 225,950 and 22,042 filament segments were selected for THF and PHF-like reconstruction, respectively. Initial 3D models of THF and PHF-like filaments were generated from 2D class averages using relion_helix_inimodel2d with cross-over distances of 90 nm and 85.5 nm, respectively. Following initial 3D auto-refinement, Bayesian polishing was performed for the THF dataset, followed by an additional round of 3D auto-refinement for both the THF and PHF-like datasets. The final cryo-EM maps of THF and PHF-like filaments were obtained at resolutions of 3.42 and 7.31 Å, respectively, after post-processing based on the FSC = 0.143 criterion.

Detailed workflows for cryo-EM data processing and 3D reconstruction are presented in Supplementary Fig. S1 and Table S1.

### NMR measurements

NMR spectra were acquired at 25°C on a 600 MHz Avance I spectrometer equipped with a 5-mm TCI triple-resonance cryogenic probe (Bruker). For Rheo-NMR measurements, a stationary inner rod (μRheo-NMR, Airpro) was inserted into an NMR tube (BMS-005B, Shigemi), as described previously [20, 29]. Rheo-NMR experiments were performed by spinning the NMR tube at rotational frequencies of 7 and 35 Hz, corresponding to average shear rates of 136 and 680 s^−1^, respectively. The NMR sample was prepared by lyophilizing a solution of 20 μM tau dGAE, 200 μM ThS, 2.58 mM sodium phosphate pH 7.4, and 2.58 mM DTT and reconstituting the dried material in D_2_O. One-dimensional ^1^H NMR spectra were acquired using the pulse program *zgesgp* with excitation-sculpting water suppression. The deuterium lock was maintained throughout the measurements. Spectra were recorded continuously with approximately 15.4-minutes intervals, and were processed and analyzed using TopSpin 4.3.3 (Bruker). After the measurements, all samples, including the quiescent control, were visually inspected for aggregates.

### Fluorescence experiments

(E,E)-1-Fluoro-2,5-bis(3-hydroxycarbonyl-4-hydroxy)-styrylbenzene (FSB, Santa Cruz Biotechnology), curcumin (Nacalai Tesque), Thioflavin-S (Sigma-Aldrich), Thioflavin-T (Sigma-Aldrich), and Congo red (Nacalai Tesque) fluorescence was quantified on a FluoroMax4 (HORIBA) spectrometer at 25°C. Fluorescence was excited at 380 nm (FSB), 440 nm (curcumin), 390 nm (Thioflavin-S), 440 nm (Thioflavin-T), and 540 nm (Congo red), respectively. The emission spectra were acquired with a slit width of 5 nm in the range of 450−650 nm (FSB), 460−800 nm (curcumin), 410−600 nm (Thioflavin-S), 460−580 nm (Thioflavin-T), and 570−740 nm (Congo red), respectively. Tau fibrils were diluted to a final concentration of 0.5 μM (defined as the concentration of monomers) in 10 mM potassium phosphate buffer pH 7.4, containing the respective dye (1.25 μM FSB, 25 μM curcumin, 2.5 μM Thioflavin-S, 2.5 μM Thioflavin-T, or 2.5 μM Congo red). The spectral contribution of the buffer was subtracted from the acquired spectra.

### Curve Fitting of ThS ^1^H Rheo-NMR Chemical Shift Time Courses

The time-dependent chemical shifts of ThS resonances were analyzed using in-house scripts written in Python 3.12.13. Each time course was fitted independently to Equation 1 using SciPy [30]. Initial parameter estimates were obtained by global optimization using differential evolution [31], followed by bounded nonlinear least-squares refinement using the *curve_fit* function. The hybrid model was compared with exponential-only and Gompertz-only models [32] using the residual sum of squares (RSS), coefficient of determination (*R*^2^), corrected Akaike information criterion (AICc) [33], and Bayesian information criterion [34]. Parameter uncertainty was assessed using a moving-block residual bootstrap [34] with a block length of seven data points and 500 bootstrap replicates. Contiguous blocks of residuals from the best-fit model were resampled with replacement and added to the fitted trajectory to generate bootstrap datasets, each of which was refitted. Parameter standard errors (SEs) were estimated as the standard deviations of the parameter estimates obtained from successful bootstrap fits.

