## supplemental data for "Rheo-NMR tracking with Thioflavin-S reveals shear-dependent divergence in tau fibril formation"

**Supplementary Methods**

**Curve fitting of protein-derived ^1^H NMR signal intensities**

The time-dependent intensities *I*(*t*) of the selected protein-derived ^1^H NMR signal were analyzed using decay functions. The modified sigmoidal function was defined as previously described [1]:

$$I(t)=I_{0}\left[ 1-(1-C)\left[ 1+\alpha\exp\{-k(t-t_{m})\} \right]^{-1/\alpha} \right]$$

(Eq. 2)

Here, *I*_0_ is the upper asymptotic intensity, *C* is the residual intensity fraction at the lower plateau, *k* determines the apparent steepness of the transition, *t*_m_ is the inflection time, and *α* determines the asymmetry of the curve.

The Gompertz decay function used for comparison was defined as

$$I(t)=y_{\infty}+A\left[ 1-\exp\left( -\exp\{-k(t-t_{m})\} \right) \right]$$

(Eq. 3)

where *y*_∞_ is the lower asymptotic intensity, *A* is the fitted amplitude, *k* determines the steepness of the transition, and *t*_m_ is the inflection time.

The single-exponential decay function was defined as

$$I(t)=y_{\infty}+A\exp(-kt)$$

(Eq. 4)

where *y*_∞_ is the basement intensity and *k* denotes the apparent decay rate constant.

The modified sigmoidal and Gompertz functions were compared for the low-shear time course, whereas the single-exponential and Gompertz functions were compared for the high-shear time course. Initial parameter estimates were obtained by global optimization using differential evolution, followed by bounded nonlinear least-squares refinement. Model performance was evaluated using the residual sum of squares, coefficient of determination (*R*^2^), and corrected Akaike information criterion (AICc) [2]. The residual variance was counted as an additional estimated parameter when calculating AICc.

Parameter uncertainty and model-ranking stability were evaluated using a moving-block residual bootstrap [3] with seven-point blocks and 500 replicates. Resampled residual blocks were added to the fitted trajectory, and the resulting datasets were refitted. Parameter standard errors (SEs) were estimated as the standard deviations of the parameter estimates obtained from successful bootstrap fits. Model-selection frequency was defined as the proportion of bootstrap datasets in which each candidate model had the lowest AICc.

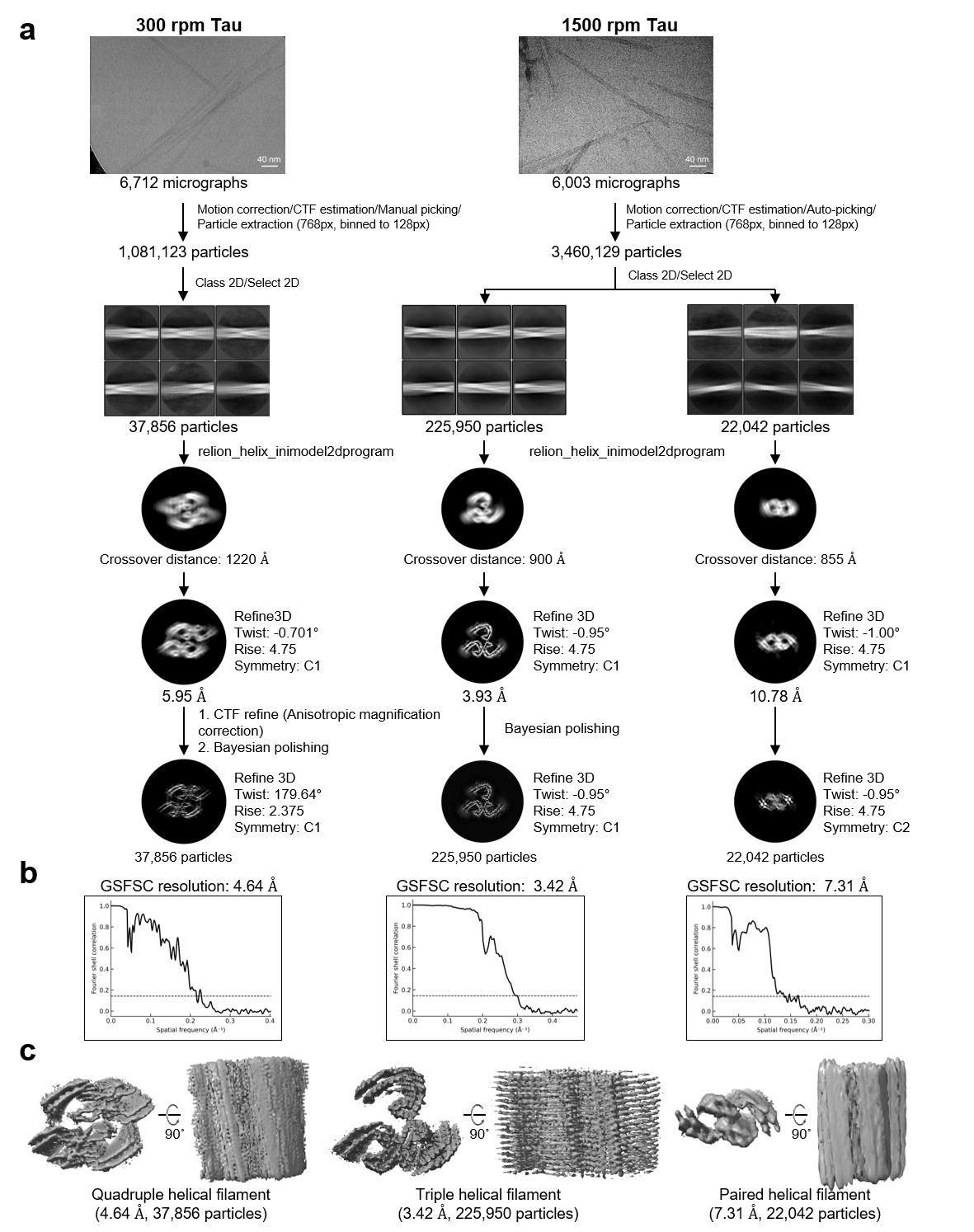
**Supplementary Figures**

**Figure S1. Cryo-EM data processing and 3D reconstruction of tau filaments. a**, Data processing workflow performed using RELION [4] for tau filaments prepared at 300 rpm (left) and at 1500 rpm (right). **b**, Fourier Shell Correlation (FSC) curves. Gold-standard FSC (GSFSC) resolution is defined as the frequency at which the curve first crosses the FSC threshold of 0.143. **c**, Two views of the refined 3D cryo-EM maps of tau filaments, shown at orientations differing by 90˚.

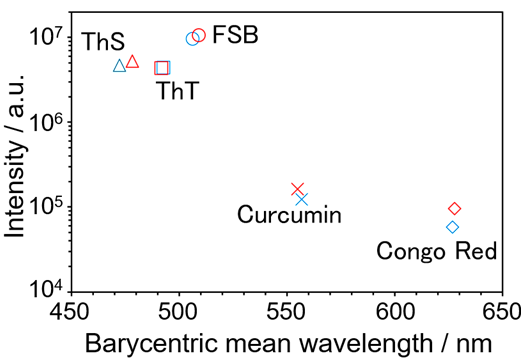

**Figure S2. Comparison of fluorescence responses of amyloid-binding dyes to tau fibrils prepared at different agitation speeds.** Peak fluorescence intensity and barycentric mean wavelength data are shown for FSB (circles), curcumin (crosses), Thioflavin-S (triangles), Thioflavin-T (squares), and Congo red (diamonds). Blue and red indicate tau fibrils prepared at 300 and 1500 rpm, respectively.

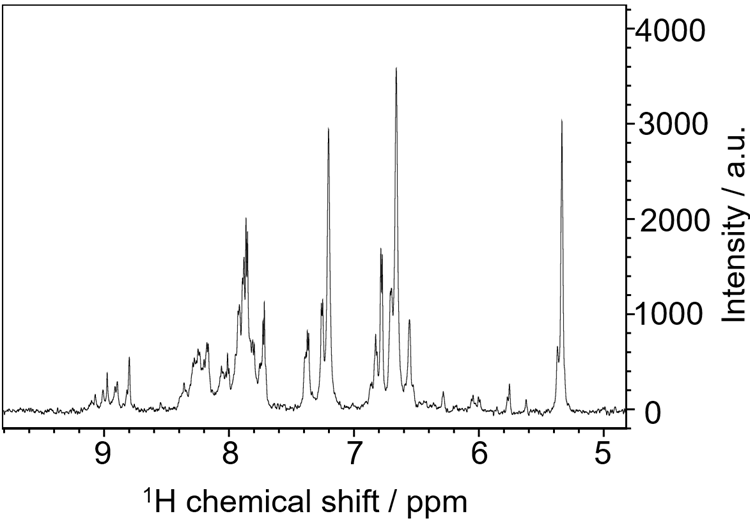

**Figure S3. ^1^H NMR spectrum of ThS in DMSO-d_6_.** The sample contained 200 μM ThS in DMSO-d_6_ (99.9% atom%-D, Cambridge Isotope Laboratories).

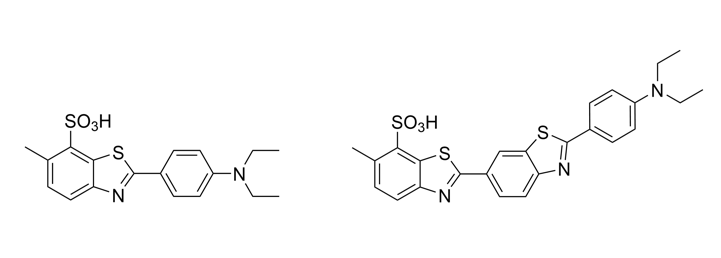

**Figure S4. Chemical structures of two major components of ThS.** Commercial ThS is a heterogeneous mixture. The chemical structures of two major components are shown based on a previous NMR analyses of ThS [5].

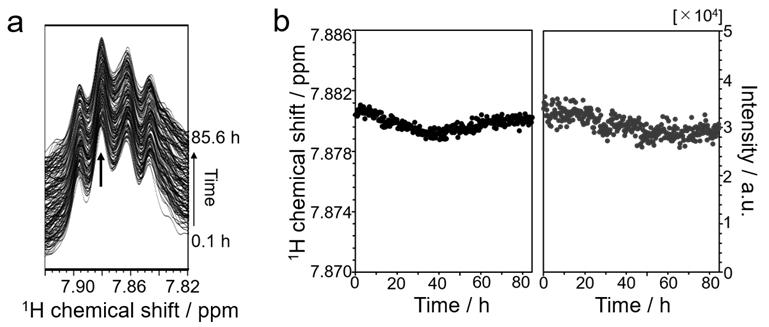

**Figure S5. Time-resolved ThS ^1^H NMR analysis in the presence of tau under quiescent conditions.** **a**, Time-resolved ^1^H NMR spectra of ThS. **b**, Time-dependent chemical shift and signal intensity of the ThS peak around 7.87 ppm. The analyzed peak is indicated by an arrow in **a**.

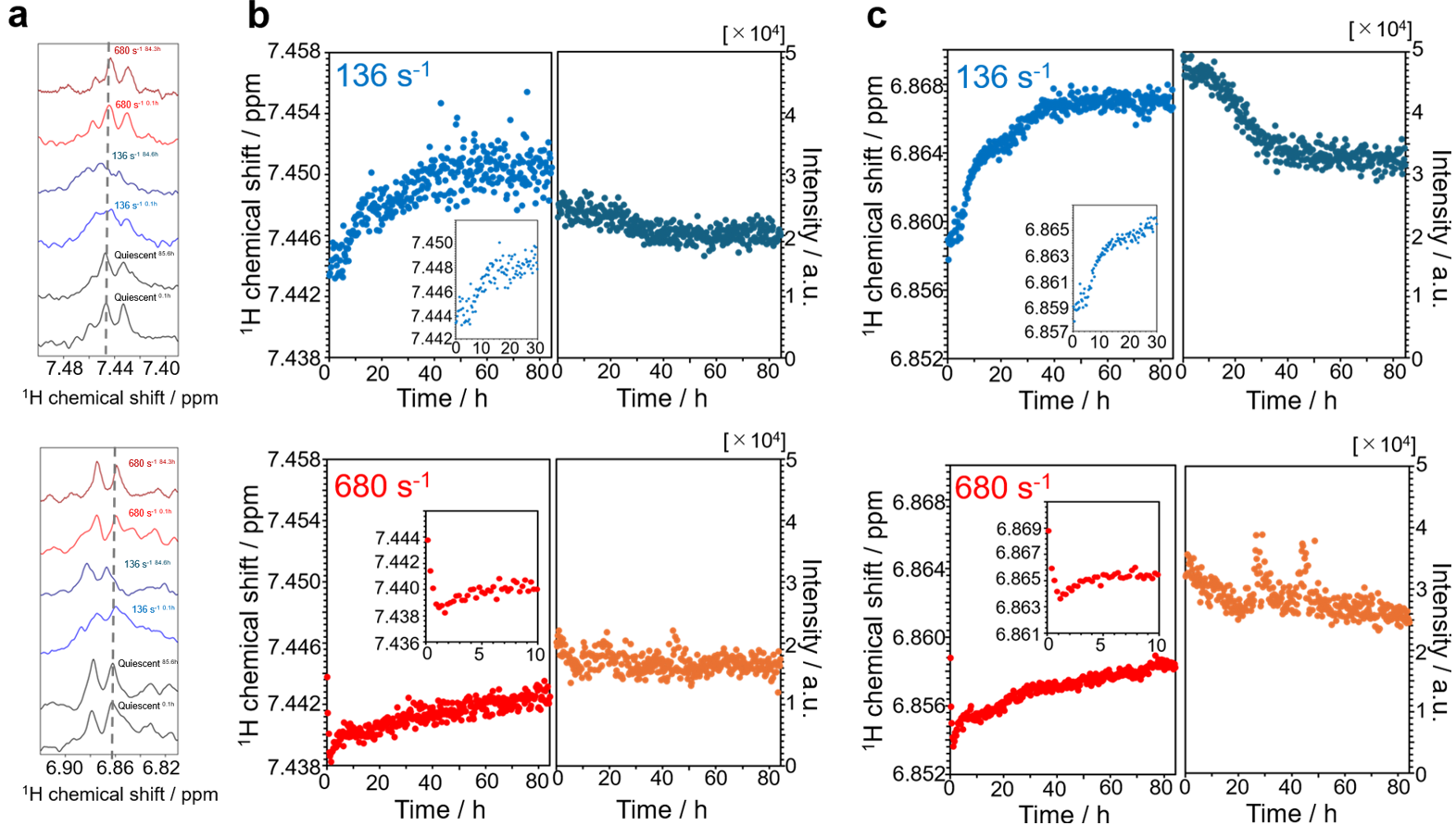

**Figure S6. Time-resolved changes in additional ThS ^1^H NMR peaks under low- and high-shear conditions. a**, One-dimensional ¹H NMR spectrum of ThS, with the analyzed peaks indicated by dashed lines. **b, c**, Time-dependent chemical shift and signal intensity changes of the ThS peaks around 7.44 ppm (**b**) and 6.86 ppm (**c**) under low shear (136 s⁻¹, top) and high shear (680 s⁻¹, bottom). Insets show enlarged views of the early time regions of the chemical shift plots.

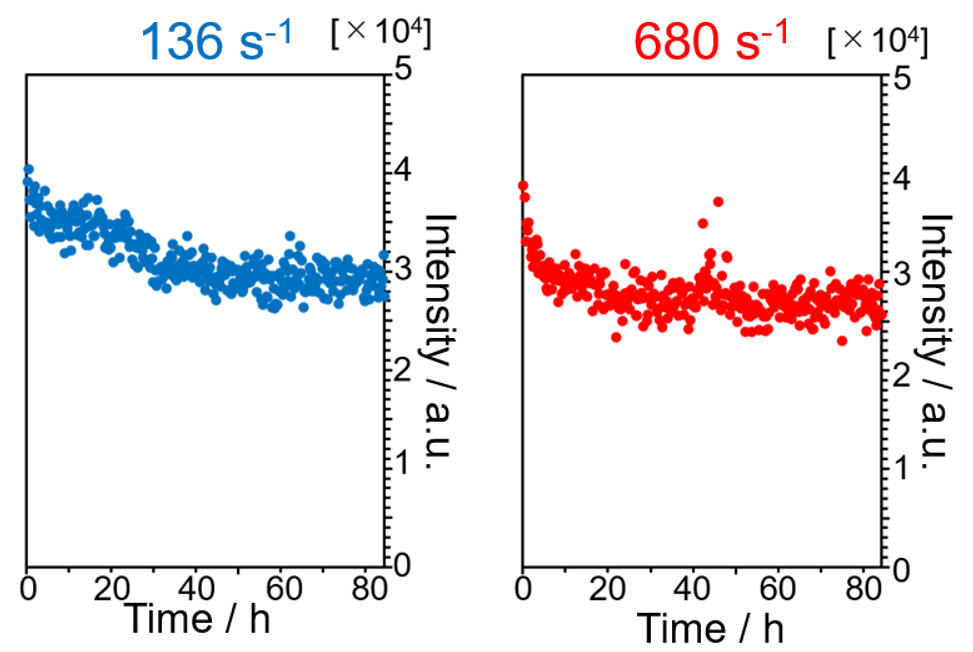

**Figure S7. Time-dependent changes in ThS peak 1 intensity under low and high shear.**　Time courses of ThS peak 1 intensity under low shear (136 s⁻¹, left, blue) and high shear (680 s⁻¹, right, red).

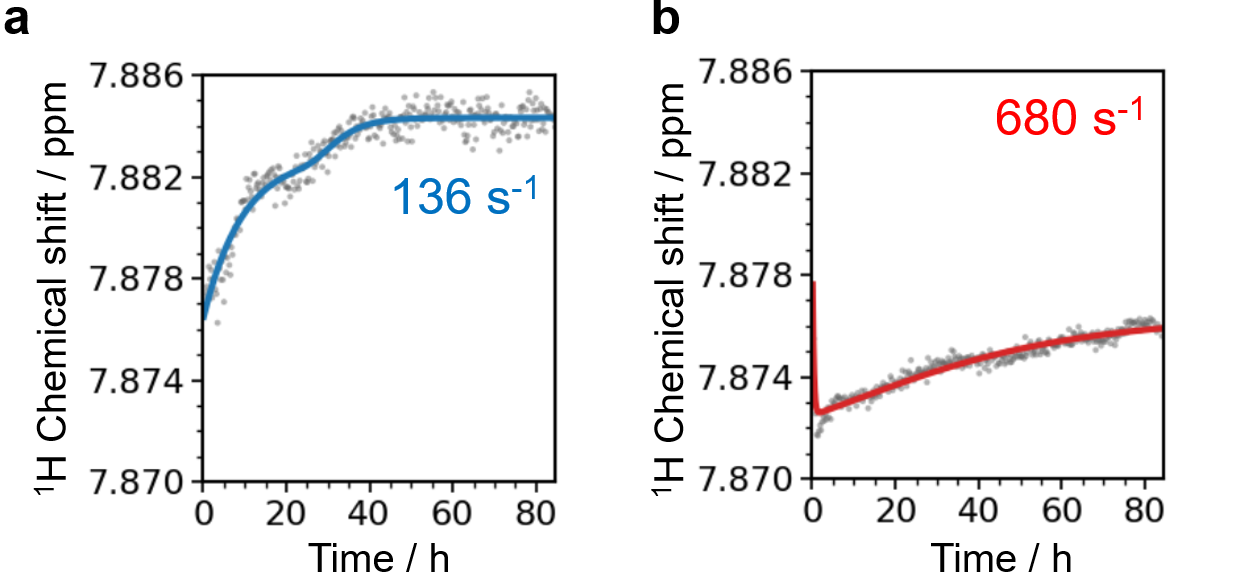

**Figure S8. Fitting of the ThS peak 1 chemical-shift time courses under low- and high-shear conditions.** Time-dependent chemical shifts of ThS peak 1 under low shear (136 s^−1^, **a**) and high shear (680 s^−1^, **b**) were fitted using the function defined in eq. 1. Symbols represent the experimental values, and solid lines represent the fitted trajectories. The fitted parameters are summarized in Table S2.

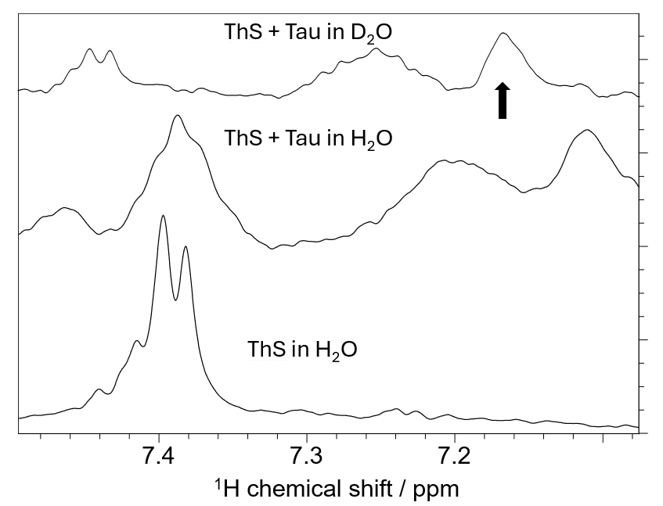

**Figure S9. Detection of tau-derived aromatic ¹H NMR signals in D₂O buffer.** Stacked ¹H NMR spectra of ThS alone in H₂O buffer (bottom) and, ThS with tau in H₂O (middle) and in D₂O (top) buffer. The tau-derived resonance at 7.16 ppm remains detectable in D₂O buffer, consistent with its assignment to non-exchangeable aromatic protons.

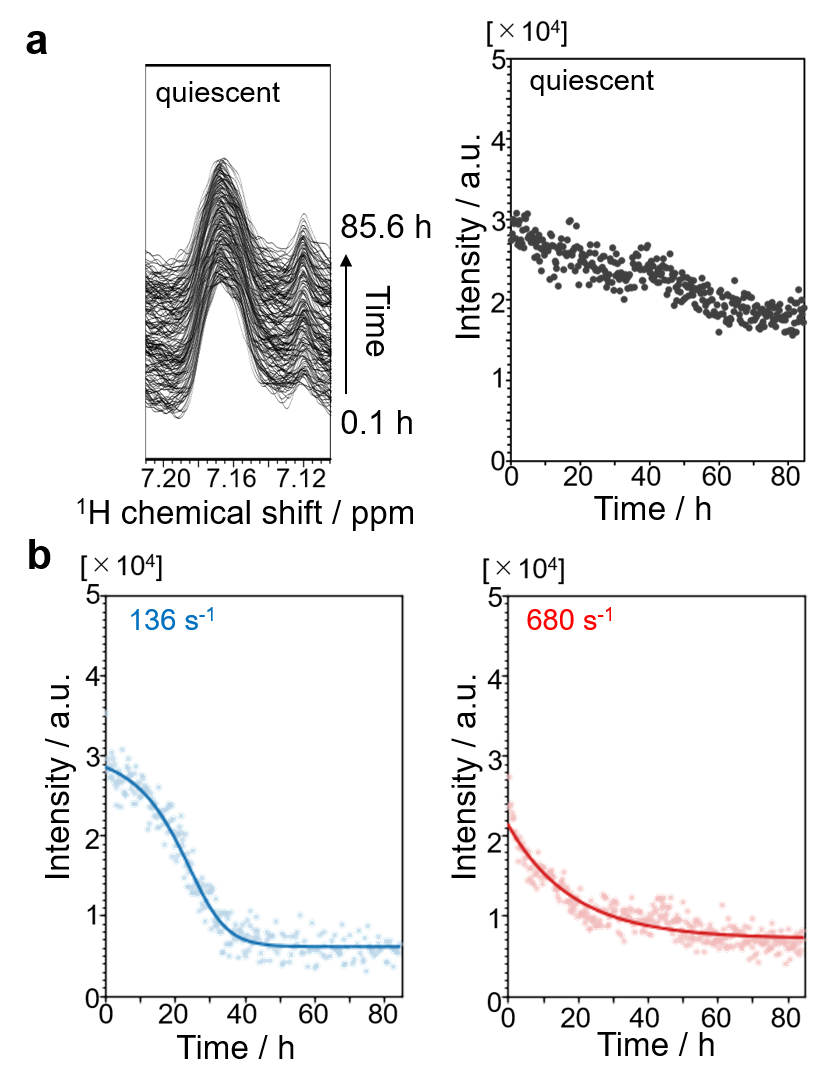

**Figure S10. Tau aromatic ¹H NMR signal changes under quiescent conditions and kinetic fits under shear. a,** Time-resolved ¹H NMR spectra (left) and the corresponding signal-intensity time course (right) of the tau aromatic signal at 7.16 ppm under quiescent conditions. Spectra are arranged chronologically from bottom to top. **b,** Signal-intensity time courses under low shear (136 s⁻¹, left) and high shear (680 s⁻¹, right), fitted using the modified sigmoidal and single-exponential decay functions, respectively. Points represent measured intensities, and solid lines represent the fitted curves. The quiescent data were not fitted.

**Supplementary Tables**

**Table S1. Cryo-EM data collection and processing statistics**

|  | QHF (300 rpm) | THF (1500 rpm) | PHF (1500 rpm) |
| --- | --- | --- | --- |
| Microscope | Krios G4 | | |
| Magnification | 105,000 | | |
| Voltage (kV) | 300 | | |
| Electron exposure (e^–^/Å^2^) | 55.8 | | |
| Camera | K3/BioQuantum | | |
| Pixel size (Å) | 0.8285 | | |
| Data processing program | RELION-5.1.0 (commit: 45f0a3) | | |
| Movies | 6,712 | 6,003 | 6,003 |
| Final particle images (no.) | 37,856 | 225,950 | 22,042 |
| Symmetry imposed | *C*1 | *C*1 | *C*2 |
| Helical rise (Å) | 2.375 | 4.750 | 4.750 |
| Helical twist (°) | 179.64 | -0.950 | -0.950 |
| Map resolution (Å) | 4.64 | 3.42 | 7.31 |
| FSC threshold | 0.143 | 0.143 | 0.143 |

**Table S2. Model comparison and fitted parameters for ThS peak 1 chemical-shift time courses under low and high shear.** **a**, Comparison of the hybrid (eq. 1), exponential-only (eq. 4), and Gompertz (eq. 3) models using *R*^2^ and AICc. ΔAICc is relative to the lowest AICc under each condition. Model-selection frequency indicates the percentage of bootstrap datasets in which each model had the lowest AICc; residual variance was counted as an estimated parameter. **b**, Best-fit parameters of eq. 1 with bootstrap standard errors (SEs). Both analyses used 500 moving-block residual-bootstrap replicates. Under high shear, *t*_m_ reached its lower fitting bound and was poorly constrained.

**a**

| **Shear rate / s⁻¹** | **Model** | **R²** | **AICc** | **ΔAICc** | **Bootstrap best-model frequency** |
| --- | --- | --- | --- | --- | --- |
| 136 | Hybrid | 0.9328 | −5000.62 | 0.00 | 99.8% |
| 136 | Exponential only | 0.9237 | −4964.94 | 35.68 | 0.2% |
| 136 | Gompertz only | 0.9213 | −4952.64 | 47.98 | 0% |
| 680 | Hybrid | 0.9417 | −5435.83 | 0.00 | 100% |
| 680 | Exponential only | 0.0223 | −4514.21 | 921.62 | 0% |
| 680 | Gompertz only | 0.8567 | −5143.93 | 291.90 | 0% |

**b**

| **Shear rate / s⁻¹** | ***δ*_0_ / ppm** | ***A*_exp_ / ppm** | ***k*_e_ / h⁻¹** | ***A*_sig_ / ppm** | ***k*_d_ / h⁻¹** | ***t*_m_ / h** |
| --- | --- | --- | --- | --- | --- | --- |
| 136 | 7.87641 ± 0.00031 | 0.00641 ± 0.00040 | 0.105 ± 0.024 | 0.00791 ± 0.00032 | 0.194 ± 0.197 | 30.85 ± 2.48 |
| 680 | 7.88261 ± 0.00079 | −0.01255 ± 0.00147 | 3.27 ± 0.42 | −0.00615 ± 0.00072 | 0.0286 ± 0.0057 | 0.00 ± 7.51 |

**Table S3. Model comparison and fitted parameters for protein-derived ^1^H NMR signal attenuation.** **a**, Model comparison using AICc under low (136 s^-1^) and high (680 s^-1^) shear. **b**, Parameters of the AICc-selected modified sigmoidal (low shear) and exponential (high shear) models with bootstrap standard errors (SEs). ΔAICc, model-selection frequency, and bootstrap settings are as described in Table S2.

**a**

| **Shear rate / s⁻¹** | **Model** | **R²** | **AICc** | **ΔAICc** | **Bootstrap best-model frequency** |
| --- | --- | --- | --- | --- | --- |
| 136 | Modified sigmoidal | 0.9596 | 3870.28 | 0.00 | 100% |
| 136 | Gompertz | 0.9563 | 3888.16 | 17.88 | 0% |
| 680 | Exponential | 0.8623 | 4786.51 | 0.00 | 76.2% |
| 680 | Gompertz | 0.8618 | 4789.83 | 3.31 | 23.8% |

**b**

**Low shear (136 s⁻¹): Modified sigmoidal model**

| ***I*_0_ / a.u.** | ***C*** | ***α*** | ***k* / h⁻¹** | ***t*_m_ / h** |
| --- | --- | --- | --- | --- |
| 30,469 ± 1,571 | 0.1995 ± 0.0104 | 2.30 ± 1.13 | 0.206 ± 0.036 | 24.24 ± 1.13 |

**High shear (680 s⁻¹): Exponential model**

| ***y*_∞_ / a.u.** | ***A* / a.u.** | ***k* / h⁻¹** | ***τ* / h** |
| --- | --- | --- | --- |
| 7,123 ± 288 | 14,273 ± 561 | 0.0543 ± 0.0050 | 18.41 ± 1.72 |
